# High-depth whole-genome sequencing of 181 Bangladeshi rice (*Oryza sativa*) cultivars: a genomic resource for association mapping, validated with grain color and shape

**DOI:** 10.64898/2026.12.08.772315

**Authors:** Andres Aguilar-Ariza, Md. Rafiqul Islam, Mirza Mofazzal Islam, Md. Abdul Kader, Toru Fujiwara, Takehiro Kamiya

## Abstract

Bangladeshi rice (*Oryza sativa* L.) includes modern high-yielding varieties released by national breeding institutes and diverse traditional landraces, but no high-depth whole-genome sequencing (WGS) panel has been available for this germplasm. We purified 181 Bangladeshi cultivars by single-seed descent, sequenced each at high depth, and cataloged genome-wide SNPs and INDELs. Comparison with the 3,000 Rice Genomes reference set showed that the panel consists mainly of *indica* breeding lines, together with *aromatic* and *aus* cultivars, and that cultivars grown in different seasons are not genetically separated. To test whether the panel can locate trait genes, we measured grain color and grain dimensions of brown rice by image analysis and performed genome-wide association studies (GWAS). For pericarp color, GWAS detected *Rc*, including its domestication-associated frameshift deletion, and identified cultivars that retain functional *Rc* alleles. For grain width and length, GWAS identified promoter structural variation in *GW5* and a premature stop codon in *GS3* as the main determinants. Secondary grain-length peaks on chromosome 3 showed no independent effect once the *GS3* genotype was accounted for, indicating that they reflect long-range linkage disequilibrium with *GS3* across the centromeric region. Combinations of *GW5* promoter haplotypes and *GS3* alleles divided *indica* cultivars into four classes with grain shapes ranging from short and bold to long and slender. This publicly available WGS panel provides a foundation for genetic studies and marker-assisted breeding of Bangladeshi rice.

**Article summary:** Rice is the main staple food in Bangladesh, but its breeding germplasm has lacked a public, high-depth genome resource. The authors sequenced the genomes of 181 Bangladeshi rice cultivars, including modern varieties and traditional landraces, and measured grain color and shape from seed images. Genome-wide association analysis located the known genes for pericarp color (*Rc*), grain width (*GW5*), and grain length (*GS3*), showing that the panel can find trait genes. Secondary grain-length signals on chromosome 3 were explained by linkage with *GS3*. The openly released data support genetic research and marker-assisted breeding of South Asian rice.

## Introduction

Rice (*Oryza sativa* L.) is a staple food for more than half of the world’s population and is structured into five major genetic subpopulations (*indica*, *tropical japonica*, *temperate japonica*, *aromatic*, and *aus*; Garris et al. 2005). In Bangladesh, rice security is effectively equated with food security (Kabir et al. 2015). The country is the world’s third-largest rice producer after India and China, harvesting 60.6 million tonnes of paddy in 2024 (FAOSTAT 2026) from about 11.4 million ha, or 77% of its cropped area (Sarkar et al. 2022). Rice supplies 64% of the national dietary energy supply (1,689 of 2,633 kcal per capita per day), the highest share of any country, and per-capita rice supply (256 kg per year) ranks third worldwide (FAOSTAT 2026).

Rice is cultivated across three seasons: premonsoon Aus, monsoon Aman, and irrigated Boro grown in the dry season. Among these, irrigated Boro crop accounting for an expanding share of national production (Al Mamun et al. 2021). National institutes, chiefly the Bangladesh Rice Research Institute (BRRI) and the Bangladesh Institute of Nuclear Agriculture (BINA), have released modern high-yielding varieties (Sarkar et al. 2022), yet traditional and older cultivars remain widely grown (Kretzschmar et al. 2018), and national genebanks conserve extensive local germplasm as a reservoir of locally adapted alleles (Khalequzzaman et al. 2012). Breeders need to combine diverse targets, such as tolerance to abiotic stresses, including drought, salinity, flooding, heat, and cold (Kabir et al. 2015; Kretzschmar et al. 2018), with evolving market preferences, from premium aromatic rice to medium and slender everyday grains (Custodio et al. 2016; Mottaleb et al. 2017). Stacking these traits efficiently requires marker-assisted selection, which in turn depends on knowing which functional alleles segregate in the local breeding pool.

Applying whole-genome sequencing (WGS) to regional germplasm panels provides a direct framework for cataloging population structure, breeding history, and functional variation. Global initiatives such as the 3,000 Rice Genomes Project (3K) have established a broad foundation for rice genomics, but they represent Bangladeshi germplasm mainly through genebank accessions sequenced at moderate depth (mean ∼14×; The 3,000 Rice Genomes Project 2014; Wang et al. 2018). High sequencing depth allows insertions and deletions (INDELs), promoter structural variants, and rare alleles to be genotyped reliably in individual accessions, which is important when such variants are to serve directly as breeding markers. To date, no publicly available, high-depth WGS diversity panel has been established spanning both modern varieties from BRRI and BINA and traditional Bangladeshi landraces.

DNA marker-assisted selection is essential for efficiently combining multiple desirable traits into a single cultivar, but applying it first requires knowing which causal genes and alleles are present in Bangladeshi breeding materials. Grain shape and pigmentation are well suited for this purpose: both strongly influence consumer acceptance and market value (Juliano and Villareal 1993; Calingacion et al. 2014; Custodio et al. 2016, 2019; Shao et al. 2014), and their major determinants span distinct classes of causal polymorphism (Zuo and Li 2014; Li et al. 2019). Grain length is governed principally by *GS3*, in which a C-to-A nonsense mutation in exon 2 (C55*) produces the long-grain phenotype widely deployed in modern breeding (Fan et al. 2006; Mao et al. 2010), whereas grain width is driven primarily by promoter structural variation in *GW5* (*qSW5*) (Shomura et al. 2008; Weng et al. 2008; Duan et al. 2017; Liu et al. 2017). For grain pigmentation, red pericarp, valued alongside other pigmented rices for its antioxidant proanthocyanidins (Shao et al. 2014), is controlled mainly by *Rc*, where a 14-bp frameshift deletion converted red pericarp to white during domestication (Sweeney et al. 2006). Hull pigmentation, which is removed by dehulling, is governed by separate loci such as *BH4*, in which a 22-bp deletion abolishes black hull color (Zhu et al. 2011).

Dissecting these traits across diverse germplasm also requires accurate, objective phenotyping to match high-density resequencing. Manual caliper measurements and simple two-dimensional thresholding can introduce bias when grains touch or vary widely in pigmentation (Tanabata et al. 2012). Instance-segmentation image analysis overcomes these limitations, yielding standardized single-grain morphological measurements and device-independent CIE L*a*b* color coordinates well suited as genome-wide association study (GWAS) phenotypes (He et al. 2020; Toda et al. 2020; Ahn et al. 2023).

Here, we report high-depth whole-genome sequences for 181 single-seed-descent purified Bangladeshi rice cultivars, encompassing released BRRI and BINA varieties together with traditional landraces. We characterize the panel’s population structure and linkage disequilibrium (LD) relative to the 3K reference set and validate its utility for trait mapping through image-based GWAS of brown-rice grain color, width, and length. In addition to recovering the causal variants at *Rc*, *GW5*, and *GS3*, the validation illustrates how population structure (at *BH4*) and extended pericentromeric LD around *GS3* on chromosome 3 can generate secondary association peaks. The sequencing reads, variant calls, phenotypes, and analysis scripts are openly available as a public resource for South Asian rice genetics and breeding.

## Materials and methods

### Plant materials

Seeds of 181 Bangladeshi rice accessions, comprising modern varieties developed at BRRI (n = 103) and BINA (n = 23) alongside traditional and local landraces (n = 55) obtained through Bangladesh Agricultural University (BAU), were purified by single-seed descent prior to DNA extraction and phenotyping (Table S1).

### Whole-genome sequencing and variant calling

Total genomic DNA was extracted with the DNeasy Plant Mini Kit (Qiagen). Whole-genome sequencing was performed on the DNBSEQ platform (BGI). Paired-end reads were quality-trimmed with fastp (Chen et al. 2018), aligned to the *Oryza sativa* ssp. *japonica* cv. Nipponbare reference genome (Os-Nipponbare-Reference-IRGSP-1.0; Kawahara et al. 2013) with strobealign (Sahlin 2022), and coordinate-sorted and indexed with SAMtools (Li et al. 2009). Read groups were added with GATK v4.5.0.0 (Poplin et al. 2017) AddOrReplaceReadGroups, and per-sample variants were called with GATK HaplotypeCaller in GVCF mode.

Following the GATK best-practices germline short-variant workflow, the per-sample gVCFs were jointly genotyped with GATK GenotypeGVCFs, and the resulting VCFs were combined into a genome-wide call set with GATK GatherVcfs, SortVcf, and MergeVcfs. SNPs and INDELs were separated with GATK SelectVariants and hard-filtered independently with GATK VariantFiltration. SNPs were flagged at QD < 2.0, FS > 60.0, MQ < 20.0, MQRankSum < −12.5, or ReadPosRankSum < −8.0; INDELs at QD < 2.0, FS > 200.0, or ReadPosRankSum < −20.0. Only variants passing all filters were retained, then sorted and indexed. For GWAS and LD analyses, heterozygous genotype calls were set to missing with BCFtools (Danecek et al. 2021), sites with QUAL < 30 were removed, and genotype calls with genotype quality < 20 or read depth < 9 were set to missing in PLINK 2.0 (Chang et al. 2015).

### Population structure and phylogenetic analysis

To position the accessions within global rice diversity, their genotypes were merged with the 404k Core SNP set (v0.7) of the 3K project (Wang et al. 2018), obtained from the Rice SNP-Seek Database (Mansueto et al. 2017), using PLINK v1.9 (Chang et al. 2015). Variant identifiers in both datasets were harmonized to chromosome:position format before merging, and markers with irreconcilable allele assignments were excluded. The merged set was filtered to remove markers with > 5% missing genotypes (--geno 0.05) and individuals with > 10% missing data (--mind 0.1), then LD-pruned (--indep-pairwise 50 10 0.2). PCA was run on the pruned markers (--pca), and PC1–PC2 were plotted in R (Fig. 1A).

**Figure 1.**
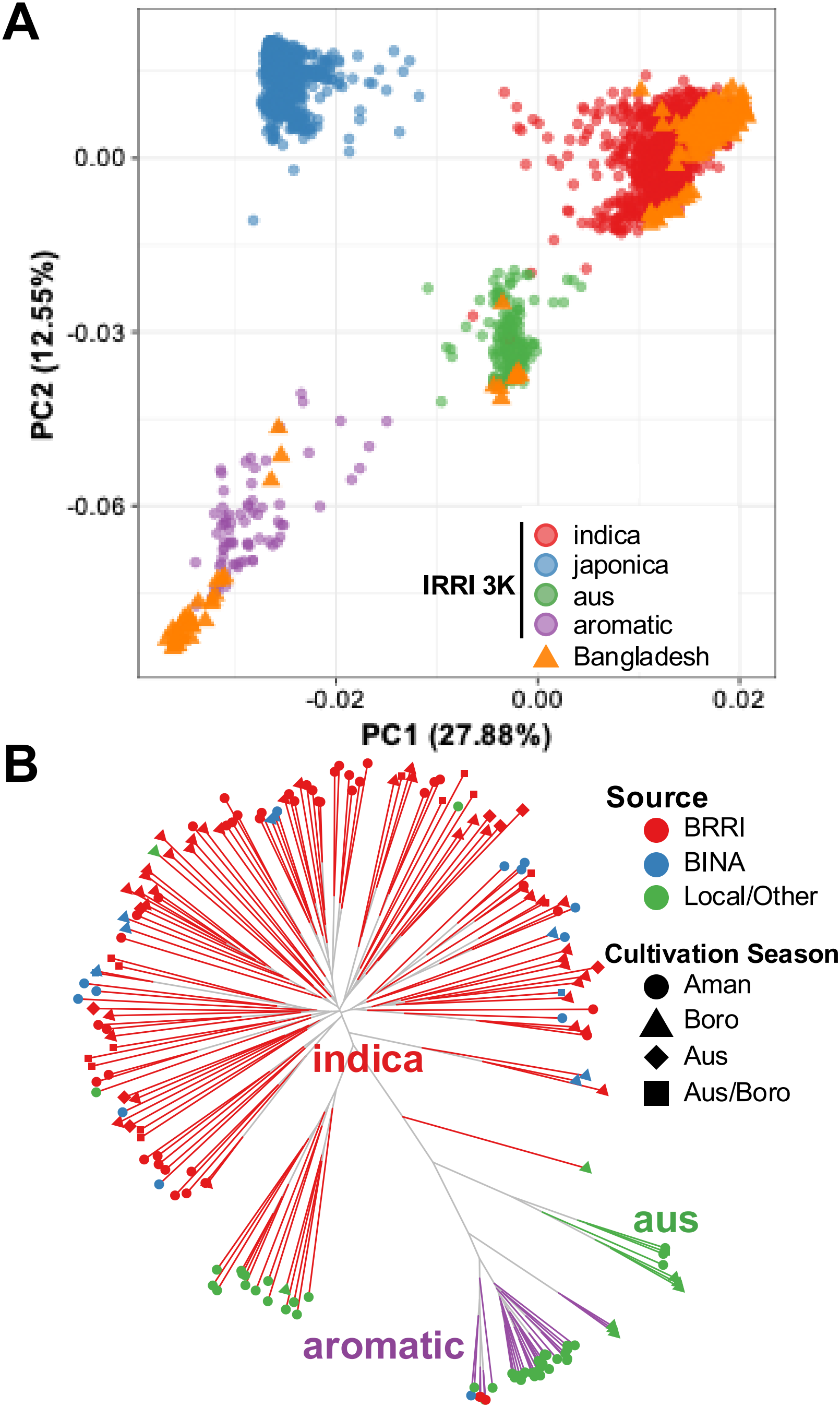
Genomic diversity and population structure of the Bangladeshi rice panel. (A) Principal component analysis (PCA) of genome-wide variants for the 181 Bangladeshi accessions analyzed jointly with reference accessions from the IRRI 3,000 Rice Genomes (3K) Project. Reference 3K accessions are colored by subpopulation (*indica*, *japonica*, *aus*, *aromatic*). (B) Neighbor-joining tree from genome-wide SNPs for the Bangladeshi panel, with branches colored by PCA-based subpopulation and tips annotated by recommended cultivation season (Aman, monsoon; Boro, dry winter; Aus, pre-monsoon; Aus/Boro) and by source (BRRI, BINA, Local/Other). Alt text: Scatter plot of the first principal components placing 181 Bangladeshi rice accessions among 3,000 Rice Genomes reference groups, and a circular phylogenetic tree annotated by breeding institute and cultivation season.

Each accession was assigned to the 3K reference subpopulation (*indica*, *japonica*, *aus*, or *aromatic*) whose centroid, the mean of PC1–PC5 over its reference accessions, was nearest in Euclidean distance; every accession was assigned to *indica*, *aus*, or *aromatic*. A neighbor-joining tree was built from the Bangladeshi accessions alone: a pairwise genetic-distance matrix computed in PLINK was passed to the nj() function of the ape package (Paradis and Schliep 2019) in R, and the unrooted tree was drawn with branches colored by PCA-based subpopulation and tips colored by breeding source, with the recommended cultivation season indicated.

### Grain morphological and colorimetric phenotyping

Dehulled brown rice from all 181 accessions (141 *indica*, 33 *aromatic*, and 7 *aus*) was scanned at 2,400 dpi using a flatbed scanner (GT-X970, Epson). Individual seeds were segmented with a Mask R-CNN instance-segmentation model with a ResNet-50 backbone (He et al. 2020), fine-tuned in PyTorch v2.2.1 on 219 training/validation images. Images were resized to 1,024 × 1,024 pixels with Pillow v10.2.0 in Python 3.9 and augmented by random rotation, translation, brightness adjustment, scaling, and shear.

Two-dimensional morphological descriptors (length, width, perimeter, area, circularity, and length-to-width [L/W] ratio) were extracted via contour analysis in OpenCV v4.10.0.81, and device-independent CIE *L*\**a*\**b*\* color values were computed using scikit-image v0.23.1 after sRGB gamma standardization. Per-grain *L*\*, *a*\*, and *b*\* distributions were summarized as accession medians (l_05, a_05, and b_05) for genetic mapping (Table S1). The grain image analysis pipeline is publicly available on GitHub (https://github.com/anaguilarar/crop-cv).

### Linkage disequilibrium

Genome-wide linkage disequilibrium (LD) was estimated from the quality-filtered biallelic SNP set, separately for the full panel and the *indica* subpopulation, using PLINK v1.9 (Chang et al. 2015). Squared allele-frequency correlations (*r*²) between SNP pairs within 1 Mb were calculated (--r2 --ld-window-kb 1000 --ld-window 999999 --ld-window-r2 0); pairwise *r*² values were binned in 5-kb intervals to estimate LD decay. In addition, to quantify extended pericentromeric LD across chromosome 3 (15.5–22.5 Mb, which spans the centromere; the short arm of chromosome 3 is ∼19.4 Mb long and the centromeric CENH3 domain spans ∼1.9 Mb; Rice Chromosome 3 Sequencing Consortium 2005; Yan et al. 2006), pairwise *r*² with the *GS3* C55* variant (Chr3:16,733,441) was computed across all *indica* SNPs in this interval from biallelic PLINK BED genotypes in R.

### Genome-wide association study

GWAS was performed for grain-shape and grain-color traits (length, width, L/W ratio, perimeter, area, circularity, and the CIE L*a*b* coordinates L*, a*, and b*). The quality-filtered biallelic SNP set was converted to PLINK binary format with PLINK 2.0 (Chang et al. 2015), keeping markers with minor allele frequency ≥ 0.05 and missing rate ≤ 0.1 (--maf 0.05 --geno 0.1 --max-alleles 2). Two panels were analyzed: all 181 accessions (“All”) and the 141 *indica* accessions (“Indica”); for the Indica panel, allele frequencies and missingness were recomputed within the subpopulation before filtering.

Associations were tested in rMVP (Yin et al. 2021) using a mixed linear model (MLM) with three leading principal components for the All panel or two PCs for the Indica panel and a VanRaden genomic relationship matrix for kinship. Phenotypes were log₁₀-transformed before analysis (log₁₀[x + |min(x)| + 1] for traits with non-positive values), variance components were estimated with the BRENT method, and genome-wide significance was set at the Bonferroni threshold (0.05/m, where m is the number of markers; −log₁₀(*P*) = 7.74 for All and 7.56 for Indica). For candidate detection, known grain-shape and seed-color genes were retrieved from Oryzabase using Trait Ontology terms (Tables S2, S3), and variants within ±5 kb of gene coordinates reaching −log₁₀(*P*) ≥ 5 were annotated with SnpEff (Cingolani et al. 2012).

GW5 promoter haplotypes were named following Duan et al. (2017), who designated the causal gene at the qSW5/GW5 locus *GSE5*: *GSE5* (no promoter deletion), *GSE5*^DEL1+IN1^ (a 950-bp deletion, DEL1, together with a 367-bp insertion, IN1), and *GSE5*^DEL2^ (a 1212-bp deletion, DEL2, as in the Nipponbare reference). Accessions were assigned to these haplotypes from read depth (25-bp bins, MAPQ ≥ 20) and soft-clipped read breakpoints at the DEL1, DEL2, and IN1 sites in each BAM file (Table S4). Local assembly of soft-clipped and unmapped reads recovered a 1,209-bp sequence absent from the Nipponbare reference at the DEL2 site (Chr5:5,360,575) in *GSE5* accessions, and showed that DEL1 removes 502 bp of the reference (Chr5:5,360,073–5,360,574) together with the adjacent 446 bp of this sequence (948 bp in total), consistent with the 1212-bp DEL2 and the 950-bp DEL1 that partially overlap (Duan et al. 2017). IN1 was identified by paired breakpoints at Chr5:5,364,764–5,364,773. Accessions carrying DEL1 without IN1 or IN1 without DEL1 were designated *GSE5*^DEL1^ and *GSE5*^IN1^, respectively, by analogy with this nomenclature.

For *GS3*, all pre-MAF QC-passed SNPs and INDELs within ±5 kb were extracted directly from the joint VCF (Table S5A) to inspect both N-terminal OSR and C-terminal TNFR/VWFC domains (Mao et al. 2010). To test whether secondary chromosome-3 peaks (*GL1D* and *GAMYBL2*–*OsMADS87*) exert effects independent of *GS3*, we performed (i) a conditional MLM in rMVP on *indica* grain length including the *GS3* C55* dosage vector alongside the two PCs as fixed covariates, and (ii) stratified non-parametric/parametric tests (Wilcoxon rank-sum and Welch’s *t*-test) plus nested ANOVA F-tests across the full cross-tabulation of *GS3* coding and *GAMYBL2*–*OsMADS87* haplotypes (Table S5B).

In R, grain traits were compared among three or more haplotype classes by one-way ANOVA followed by Tukey’s HSD (α = 0.05), and between two genotype classes by Welch’s t-test. To test whether the *BH4* association with b* was independent of *Rc*, b* was compared between *BH4* genotypes within each *Rc* allele class (Welch’s t-test) and regressed on both genotypes in an additive linear model. Figures were generated in R with rasterized high-density scatter layers embedded alongside editable vector axes.

### Use of large language models

Large language models were used to improve the language and readability of the manuscript: Gemini (Google; Gemini) and Claude (Anthropic; Claude). Claude was also used to write and run R and Python analysis; these scripts are publicly available (see Data availability), and the authors checked the code and its outputs. The authors reviewed and edited all AI-assisted text and analyses and take full responsibility for the content.

## Results

### Genomic diversity and population structure of Bangladeshi rice

To characterize the genetic diversity of Bangladeshi rice, we collected cultivars developed at BRRI (n = 103) and BINA (n = 23), together with local cultivars and landraces (n = 55). After purification by single-seed descent, we performed whole-genome sequencing on all 181 accessions, achieving sequencing depths of 49.9× to 215.9× per accession (mean 91.0×, median 85.0×; Table S1). After joint variant calling, hard filtering, and removal of variants with minor allele frequency < 0.05 or > 10% missing genotypes, 2,724,587 SNPs and 438,325 INDELs were retained; the SNPs were used for GWAS and the INDELs for candidate-gene analysis.

To place the panel within global rice diversity, we ran principal component analysis (PCA) jointly with accessions from the 3K project (The 3,000 Rice Genomes Project 2014). The analysis separated the accessions into three subpopulations (*indica*, *aus*, *a*nd *aromatic*; Fig. 1A). Assigning each accession to the nearest 3K subpopulation centroid in the space of the first five PCs classified 141 accessions as *indica*, 33 as *aromatic*, and 7 as *aus* (Fig. 1A, Table S1).

To examine relationships in the context of breeding background and cultivation practice, we built a neighbor-joining tree from genome-wide SNPs, colored its branches by subpopulation, and annotated its tips by source (BRRI, BINA, or Local/Other) and recommended cultivation season (Aman, monsoon; Boro, dry season; Aus, pre-monsoon; Aus/Boro) (Fig. 1B, Fig. S1). BRRI and BINA varieties clustered within the *indica* clade, whereas the *aromatic* and *aus* clades consisted almost entirely of traditional local landraces.

Genetic structure within the *indica* clade did not track cultivation season. Varieties adapted to contrasting environments, such as Aman and Boro, were dispersed across the *indica* branches rather than forming season-specific sub-clusters (Fig. 1B, Fig. S1), indicating that the *indica* gene pool has been deployed broadly across breeding programs regardless of target season. Consistent with a structured cultivated collection, linkage disequilibrium (LD) was extensive: mean *r*² decayed to *r*² = 0.2 by 877.4 kb in the full panel and 471.0 kb in the *indica* subpopulation (Fig. S2).

### Quantitative phenotyping of grain morphology and color

To obtain standardized phenotypes for genetic mapping across the panel, we extracted single-seed morphological and colorimetric traits from scans of brown rice (n = 181 accessions; Fig. S3, Table S1).

From each grain mask, the pipeline extracted six two-dimensional morphological traits: length, width, perimeter, area, length-to-width ratio (L/W), and circularity (Fig. S3B). For color, it read pixel-level Red–Green–Blue (RGB) values and, because RGB is sensitive to illumination, converted them to the device-independent CIE L*a*b* space; the per-grain pixel distribution of each channel was then summarized as quantiles (Fig. S3C).

### Phenotypic diversity in grain morphology and color among Bangladeshi rice

Among the 181 phenotyped accessions (141 *indica*, 33 *aromatic*, and 7 *aus*), the *indica* subpopulation was the most variable in grain morphology, spanning both long and short grains and both slender and bold types, whereas the *aus* subpopulation was more uniform. For pericarp color, the *aus* accessions stood apart with substantially higher *a*\* (redness) and lower *L*\* (lightness) values (Fig. 2), consistent with the retention of red pericarp in *aus* landraces. All six morphological traits and three color coordinates varied continuously across the panel, providing suitable phenotypes for GWAS (Fig. 2A, B).

**Figure 2.**
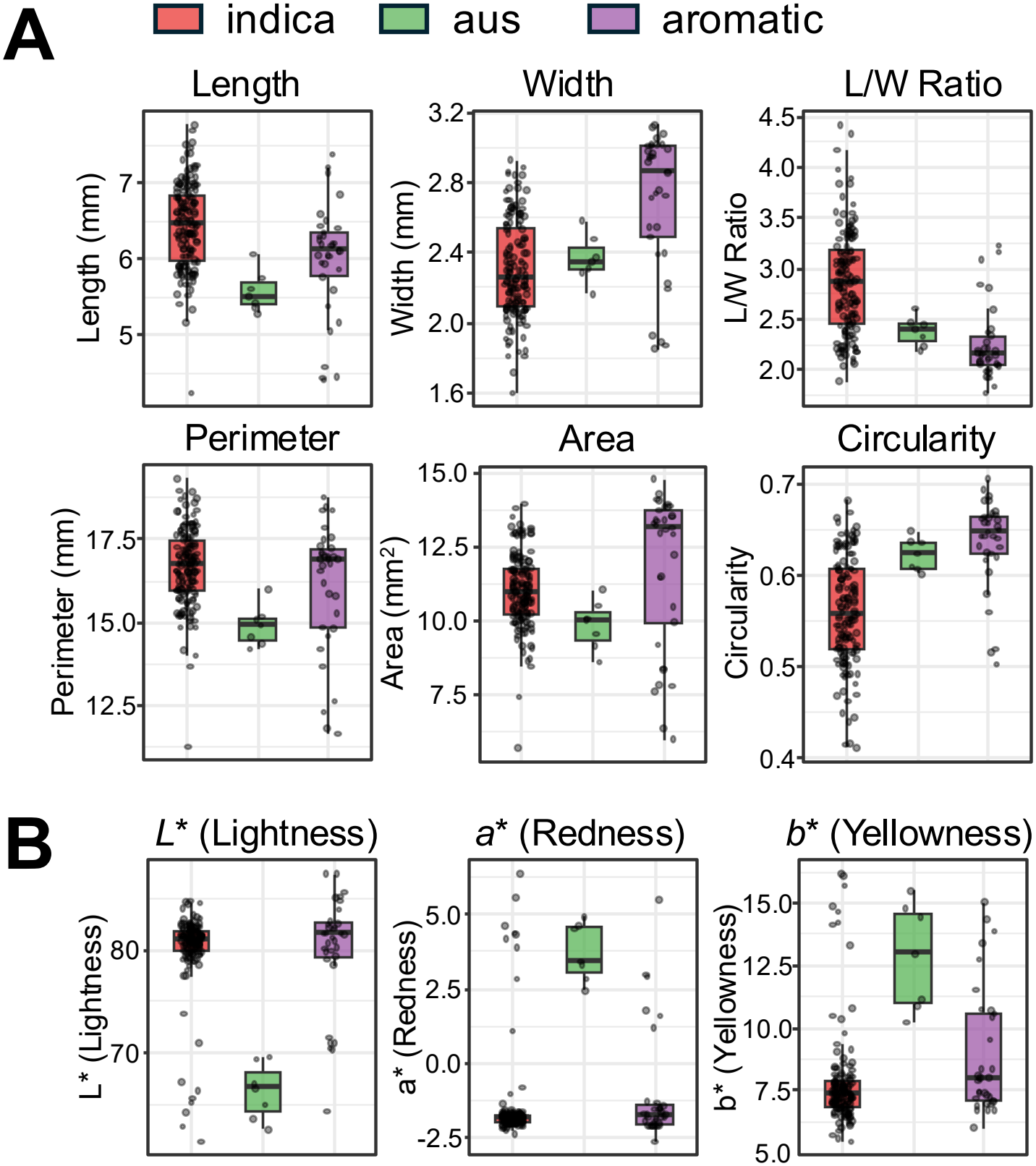
Phenotypic diversity across Bangladeshi rice subpopulations. Distributions of (A) six morphological traits: length (mm), width (mm), length-to-width (L/W) ratio, perimeter (mm), area (mm²), and circularity; and (B) three colorimetric traits: *a*\* (redness), *b*\* (yellowness), and *L*\* (lightness). Alt text: Box plots of six grain-shape traits and three color coordinates compared among the *indica*, *aromatic*, and *aus* subpopulations.

### Grain-color GWAS identifies Rc, and a *BH4* signal reflects population structure

To link GWAS peaks to known loci, we screened variants within ±5 kb of grain-shape and seed-color genes curated from Oryzabase Trait Ontology terms (Tables S2, S3) at a candidate threshold of −log₁₀(*P*) ≥ 5 and annotated them with SnpEff, in both the full ("All") and indica-only panels. The GWAS for *a*\* (redness) showed a strong peak on chromosome 7 in both the whole panel and the *indica* subpopulation (Fig. 3A, Fig. S4). The candidate-gene screen mapped this peak to *Rc*, which encodes a bHLH transcription factor that regulates proanthocyanidin biosynthesis in red rice (Sweeney et al. 2006), and the local Manhattan plot placed the strongest signal on the gene (Fig. 3C).

**Figure 3.**
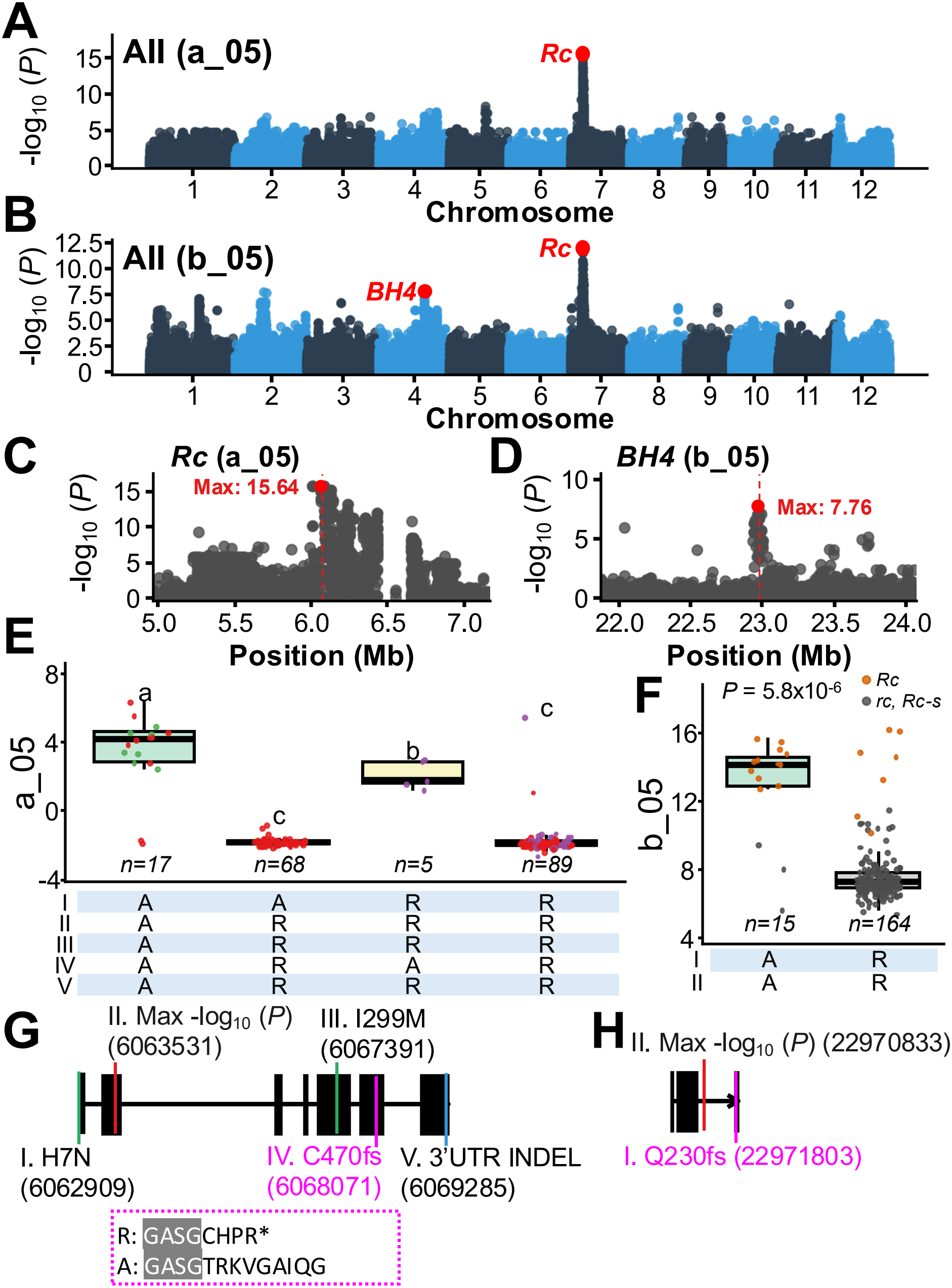
Grain-color GWAS identifies *Rc*, and a *BH4* signal for b* reflects co-occurrence with functional *Rc*. (A, B) Whole-panel Manhattan plots for the 50% quantile of the per-grain *a*\* (a_05; A) and *b*\* (b_05; B) distributions. (C, D) Local Manhattan plots around *Rc* (a_05) and *BH4* (b_05); the red dashed line marks the gene midpoint, the red point the most strongly associated variant within the gene ±5 kb, and “Max” its -log₁₀(*P*). (E) a_05 by *Rc* haplotype class defined by variants I–V in (G). Shown are the 179 accessions with complete homozygous calls at all five variants; two C470fs carriers (BRRI dhan28 and BRRI dhan97) with missing calls are excluded (Table S4). Because the *Rc-s* mutation (C451*) is not among variants I–V, the A-A-A-A-A class (n = 17) comprises 15 functional *Rc* accessions and the two *Rc-s* carriers (BRRI dhan50 and BRRI dhan80); the other five functional accessions form the R-R-R-A-R class. Different letters denote significant differences (Tukey’s HSD, *P* < 0.05). (F) b_05 by *BH4* haplotype (I–II in H); *P* value from Welch’s t-test; points are colored by *Rc* allele class (orange, functional *Rc*; gray, C470fs or *Rc-s*); 12 of the 15 Alt carriers also carry functional *Rc*, and the difference is not significant within *Rc* allele classes (see text). (G) *Rc* gene structure highlighting the five analyzed variants: I, H7N (6,062,909); II, synonymous variant with the maximum −log₁₀(*P*) (6,063,531); III, I299M (6,067,391); IV, the 14-bp frameshift deletion C470fs (6,068,071); and V, 3′-UTR INDEL (6,069,285). At variant IV (C470fs), the amino acid alignment shows the frameshift and premature stop codon (*) in the Nipponbare-type Ref (R) allele (white pericarp) relative to the intact functional Alt (A) allele (red pericarp); two additional white-pericarp accessions carry the rare *Rc-s* (C451*) allele (Table S4). (H) *BH4* structure: maximum −log₁₀(*P*) variant (II; 22,970,833) and the Q230fs frameshift (I; 22,971,803). R, reference allele; A, alternative allele; n, number of varieties. Alt text: Manhattan plots for brown-rice redness and yellowness with a peak at Rc on chromosome 7 and a secondary yellowness peak at *BH4* on chromosome 4, box plots of color by *Rc* and *BH4* haplotype with points colored by *Rc* allele class, and gene diagrams of *Rc* and *BH4*.

While the variant with maximum −log₁₀(*P*) was a synonymous change, inspection of all variants, including those below the MAF threshold, across *Rc* resolved the well-established 14-bp deletion (C470fs, Chr7:6,068,071; n = 159 white-pericarp accessions), the intact ancestral functional *Rc* allele (n = 20 red-pericarp accessions: 7 *aus*, 5 *aromatic*, and 8 *indica* cultivars including BRRI dhan84 and BINA dhan20), and the rare *Rc-s* nonsense allele (C451*, Chr7:6,068,017; n = 2 white-pericarp *indica* varieties, BRRI dhan80 and BRRI dhan50; MAF 1.1%; Fig. 3C, E, G, Table S4). Other coding SNPs at *Rc* did not alter pericarp redness independently of C470fs and *Rc-s* (Fig. 3E). Recovering *Rc* together with its causal mutations indicates that the panel and the phenotyping platform provide sufficient resolution for candidate-gene identification.

For *b*\* (yellowness) in the whole panel, the screen additionally detected *BH4* on chromosome 4 (maximum −log₁₀(*P*) = 7.76 at Chr4:22,970,833, just above the Bonferroni threshold of 7.74; Fig. 3B, D, F). *BH4* encodes an amino acid transporter that controls black hull color, and a 22-bp deletion in its third exon disrupts its function in cultivated rice (Zhu et al. 2011). At Chr4:22,971,803 the Nipponbare reference (Ref) allele lacks 22 bp that are present in the Alt allele (SnpEff annotates the Alt allele as p.Gln230fs, Q230fs, relative to the reference), consistent with the reference carrying the 22-bp deletion of *bh4*. Accessions carrying the Alt allele had higher brown-rice *b*\* values (n = 15 vs. 164; Welch’s t-test, *P* = 5.8 × 10⁻⁶; Fig. 3F, H). However, 12 of the 15 Alt carriers also carried functional *Rc* (Table S4), and within *Rc* allele classes *BH4* had no detectable effect on *b*\* (functional *Rc*: 14.26 ± 0.92 vs. 13.78 ± 2.34, n = 12 vs. 7, *P* = 0.62; C470fs: 7.75 ± 1.92 vs. 7.46 ± 1.03, n = 3 vs. 155, *P* = 0.82; Welch’s t-test). In an additive linear model including both loci, *BH4* had no significant effect (β = 0.40, *P* = 0.32), whereas *Rc* did (β = 6.38, *P* < 0.0001). In the *indica*-only panel, the *BH4* lead variant fell below the MAF threshold (4 of 141 accessions) and was not tested (Fig. S4B). Thus, the apparent *BH4* association with *b*\* is accounted for by co-occurrence with functional *Rc* rather than an independent effect of *BH4*.

### GW5 is the primary determinant of grain width in Bangladeshi rice

For grain width, a strong peak appeared on chromosome 5 in both the whole panel and the *indica* subpopulation (Fig. 4A, Fig. S5). A local Manhattan plot placed the top signal (maximum −log₁₀(*P*) = 15.30 at Chr5:5,358,972) at *GW5*, a known negative regulator of grain width (Fig. 4B; Weng et al. 2008). We combined this lead SNP with an exonic INDEL in GW5 (position 5,366,483) at which the Alt allele lacks five amino acids; accessions carrying the Alt alleles at both sites had wider grains than those carrying the Ref alleles at both sites (n = 65 vs. 104; Welch’s t-test, *P* = 2.2 × 10⁻³⁴; Fig. 4C, D).

**Figure 4.**
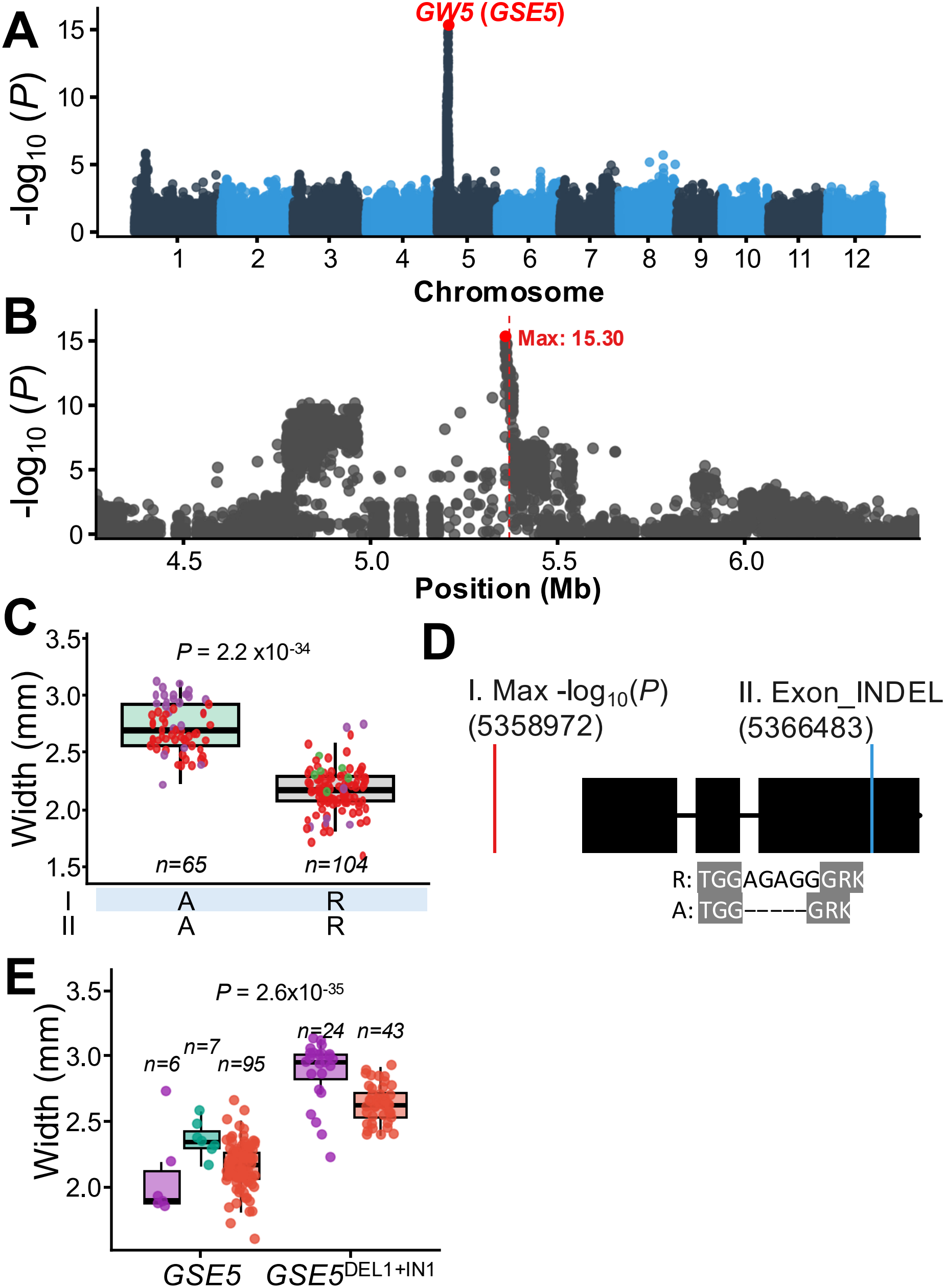
*GW5* is the primary determinant of grain width. (A) Whole-panel Manhattan plot with a single dominant peak on chromosome 5 at *GW5*. (B) Local Manhattan plot; the top signal (maximum −log₁₀(*P*) = 15.30; position 5,358,972) localizes to *GW5*. Symbols and lines as in Fig. 3C. (C) Grain width by GW5 haplotype defined by variants I and II in (D); accessions with recombinant genotypes (n = 5) or a missing call at either variant (n = 7) are excluded; *P* value from Welch’s t-test. (D) *GW5* gene structure and upstream region highlighting the lead GWAS variant (I; 5,358,972) and the exonic in-frame INDEL (II; 5,366,483); the amino acid alignment shows the five-amino-acid deletion in the Alt (A) allele relative to the Ref (R) allele. (E) Grain width across the two major *GW5* promoter haplotypes (Duan et al. 2017), *GSE5* (no promoter deletion; total n = 108) and *GSE5*^DEL1+IN1^ (total *n* = 67), excluding six accessions with rare haplotypes (Table S4). Points are grouped and colored by subpopulation (red, *indica*; purple, *aromatic*; green, *aus*); the *P* value is from Welch’s *t*-test comparing the two promoter haplotype classes overall. Alt text: Manhattan plots for grain width with a peak at *GW5* on chromosome 5, a box plot of width by GW5 haplotype, the *GW5* gene diagram, and widths of *GSE5* versus *GSE5*^DEL1+IN1^ promoter haplotypes.

Promoter variation at *GW5* has been reported to control grain width (Liu et al. 2017; Duan et al. 2017). In the nomenclature of Duan et al. (2017), 108 accessions carried *GSE5* (no promoter deletion), 67 carried *GSE5*^DEL1+IN1^, and one (Guchi Boro) carried the Nipponbare-type *GSE5*^DEL2^; the remaining five carried *GSE5*^DEL1^ (DEL1 without IN1; n = 1, Horidhan) or *GSE5*^IN1^ (IN1 without DEL1; n = 4) (Table S4). Consistent with these reports, *GSE5*^DEL1+IN1^ cultivars had wider grains than *GSE5* cultivars (n = 67 vs. 108; Welch’s t-test, *P* = 2.6 × 10⁻³⁵; Fig. 4E), supporting *GW5* promoter variation as the main source of grain-width variation in this panel.

### *GS3* drives grain length and generates LD-linked secondary peaks across chromosome 3

In both panels, GWAS for grain length yielded a single major peak on chromosome 3 centered on *GS3* (maximum −log₁₀(*P*) = 12.51 in All and 10.16 in Indica; Fig. 5A, B). The strongest functional association mapped to the well-known exon-2 nonsense mutation C55* (Chr3:16,733,441), which was the lead variant genome-wide in All (−log₁₀(*P*) = 12.51) and the strongest variant within *GS3* in Indica (−log₁₀(*P*) = 8.83). This mutation disrupts the inhibitory OSR domain and significantly lengthens grains (Fig. 5D, E). Because C-terminal frameshift or nonsense mutations in exons 3–5 of *GS3* can produce opposing short-grain effects (Mao et al. 2010), we inventoried all 438 pre-MAF polymorphic variants across *GS3* ± 5 kb in all 181 accessions (Table S5A). We found no frameshift or nonsense mutations in exons 3–5; apart from C55*, the only other segregating polymorphisms in the gene were an intron-1 14-bp deletion (MAF 0.139), the exon-5 3-bp in-frame deletion S123del (MAF 0.384), and S141C (MAF 0.329). Thus C55*, which disrupts the OSR domain, is the only known loss-of-function *GS3* allele segregating in this panel (Fig. 5D, E).

**Figure 5.**
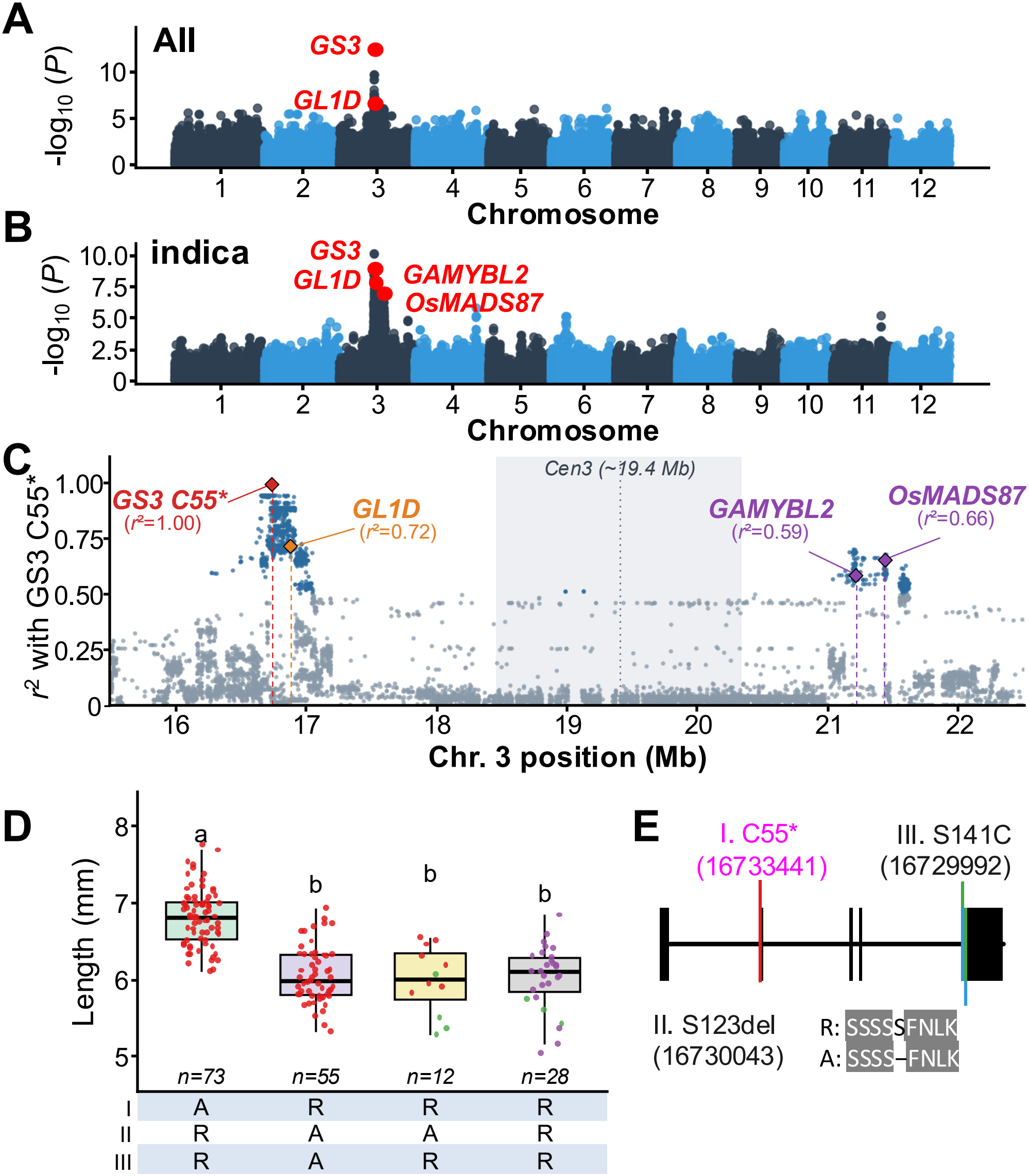
*GS3* C55* drives grain length and accounts for linked secondary peaks on chromosome 3. (A) Whole-panel Manhattan plot for grain length; the chromosome 3 peak resolves to *GS3* and the adjacent *GL1D*. (B) Indica Manhattan plot recovering *GS3*, *GL1D*, and the distal *GAMYBL2*–*OsMADS87* signal. (C) Pairwise LD (*r*²) between chromosome-3 SNPs (15.5–22.5 Mb) and *GS3* C55* in *indica*, showing LD across the chromosome 3 centromere (gray shading, approximate CENH3 domain; dotted line, ∼19.4 Mb; Rice Chromosome 3 Sequencing Consortium 2005; Yan et al. 2006) that links *GS3* C55* to *GL1D* (*r*² = 0.72), the *GAMYBL2* promoter marker (*r*² = 0.59), and the *OsMADS87* lead variant (*r*² = 0.66). (D) Grain length by *GS3* coding haplotype (I–III) in all phenotyped accessions with complete calls (n = 168); rows I–III of the genotype table below the plot are the *GS3* variants C55*, S123del, and S141C shown in (E); points are colored by subpopulation (red, *indica*; purple, *aromatic*; green, *aus*); different letters denote significant differences (Tukey’s HSD, *P* < 0.05). (E) *GS3* gene structure highlighting the three coding variants: exon-2 nonsense mutation C55* (I; 16,733,441), exon-5 3-bp in-frame deletion S123del (II; 16,730,043), and missense variant S141C (III; 16,729,992). The amino acid alignment illustrates the single-serine deletion (S123del) in the Alt (A) allele relative to the Ref (R) allele; no frameshift or nonsense mutation occurs in exons 3–5 (Table S5A). R, reference allele; A, alternative allele; *n*, number of accessions. Alt text: Grain-length Manhattan plots with chromosome 3 peaks at *GS3*, *GL1D*, and *GAMYBL2*–*OsMADS87*, a plot of LD with *GS3* C55* along chromosome 3 across the centromere, box plots of grain length by *GS3* haplotype, and the *GS3* gene diagram.

An adjacent signal at *GL1D*/*SMG3* (maximum −log₁₀(*P*) = 6.68 in All; 5.07 at the *indica GL1D* marker Chr3:16,877,583; Fig. 5A, Fig. S6; Li et al. 2022) and a distal pericentromeric peak spanning *GAMYBL2* and *OsMADS87* (Chr3:21.20–21.44 Mb; maximum −log₁₀(*P*) = 7.03 in Indica; Fig. 5B, Fig. S7B, C) also exceeded the candidate threshold. However, cross-tabulation of the 136 homozygous *indica* lines with complete 3-marker *GS3* (C55*, S123del, S141C) and 4-marker *GAMYBL2*–*OsMADS87* genotypes showed that the *GAMYBL2*–*OsMADS87* haplotype was largely nested within *GS3* haplotypes and had no detectable effect once *GS3* was accounted for (Table S5B). Within the *gs3* C55* background (A-R-R), alternative

*GAMYBL2*–*OsMADS87* haplotypes (A-R-A-A, n = 64, 6.82 ± 0.36 mm vs. R-A-R-R, n = 9, 6.90 ± 0.45 mm) showed no difference in grain length (Wilcoxon *P* = 0.52; Welch’s *t P* = 0.61). Within wild-type *GS3* (R-A-A), the same contrast (n = 3 vs. n = 49; 5.91 ± 0.11 vs. 6.08 ± 0.38 mm) was likewise non-significant (Wilcoxon *P* = 0.50; Welch’s *t P* = 0.088). Nested ANOVA confirmed that adding the 4-marker *GAMYBL2*–*OsMADS87* haplotype explained no additional variance beyond 3-marker *GS3* coding haplotypes (*F*₅,₁₂₈ = 0.744, *P* = 0.592) or 6-marker *GS3* regulatory+coding haplotypes (*F*₅,₁₂₆ = 1.114, *P* = 0.356).

Moreover, *indica* LD profiling across Chr3 15.5–22.5 Mb revealed long-range linkage disequilibrium between *GS3* C55* and both *GL1D* (*r*² = 0.72; promoter *r*² = 0.89) and the *GAMYBL2*–*OsMADS87* block on the other side of the centromere (*r*² = 0.66 for the *indica* lead SNPs at 21.38–21.45 Mb, including the *OsMADS87* lead variant Chr3:21,428,513, and *r*² = 0.59 at the *GAMYBL2* promoter marker Chr3:21,211,978; Fig. 5C).

Finally, conditioning the *indica* grain-length MLM on *GS3* C55* removed the chromosome-3 signals: −log₁₀(*P*) fell from 8.83 to 0.00 at *GS3* C55*, from 5.07 to 0.28 at *GL1D* (*P* = 0.52), and from 7.03 to 2.36 in the *GAMYBL2*–*OsMADS87* window (*P* = 0.0044), all below the candidate threshold. No variant genome-wide exceeded the Bonferroni threshold (−log₁₀(*P*) = 7.56; maximum 6.57 on Chr3 at 33.0 Mb; Fig. S7A, Table S5B). Accordingly, *GL1D* and *GAMYBL2*–*OsMADS87* are best explained as peaks generated by linkage disequilibrium with *GS3* C55*; any independent effect is too small to detect at the sample sizes available here.

### Two-locus combinations of *GS3* and *GW5* partition grain shape into discrete classes

GWAS for the grain length-to-width (L/W) ratio recovered the chromosome 3 *GS3* region and the chromosome 5 *GW5* peak in both panels (Fig. 6A). To illustrate how these two loci organize grain morphology in Bangladeshi *indica* cultivars, we grouped the 141 *indica* accessions by their *GW5* promoter haplotype (*GSE5* [I] or *GSE5*^DEL1+IN1^ [D] in Figure 6) and their genotype at *GS3* C55* (Chr3:16,733,441; Table S6). Of these, 136 (96%) fell into four *GW5* × *GS3* classes (n = 15–56; Fig. 6B–D); the remaining five carried rare *GW5* haplotypes (*GSE5*^DEL1^, n = 1; *GSE5*^IN1^, n = 2) or lacked a C55* genotype call (n = 2).

**Figure 6.**
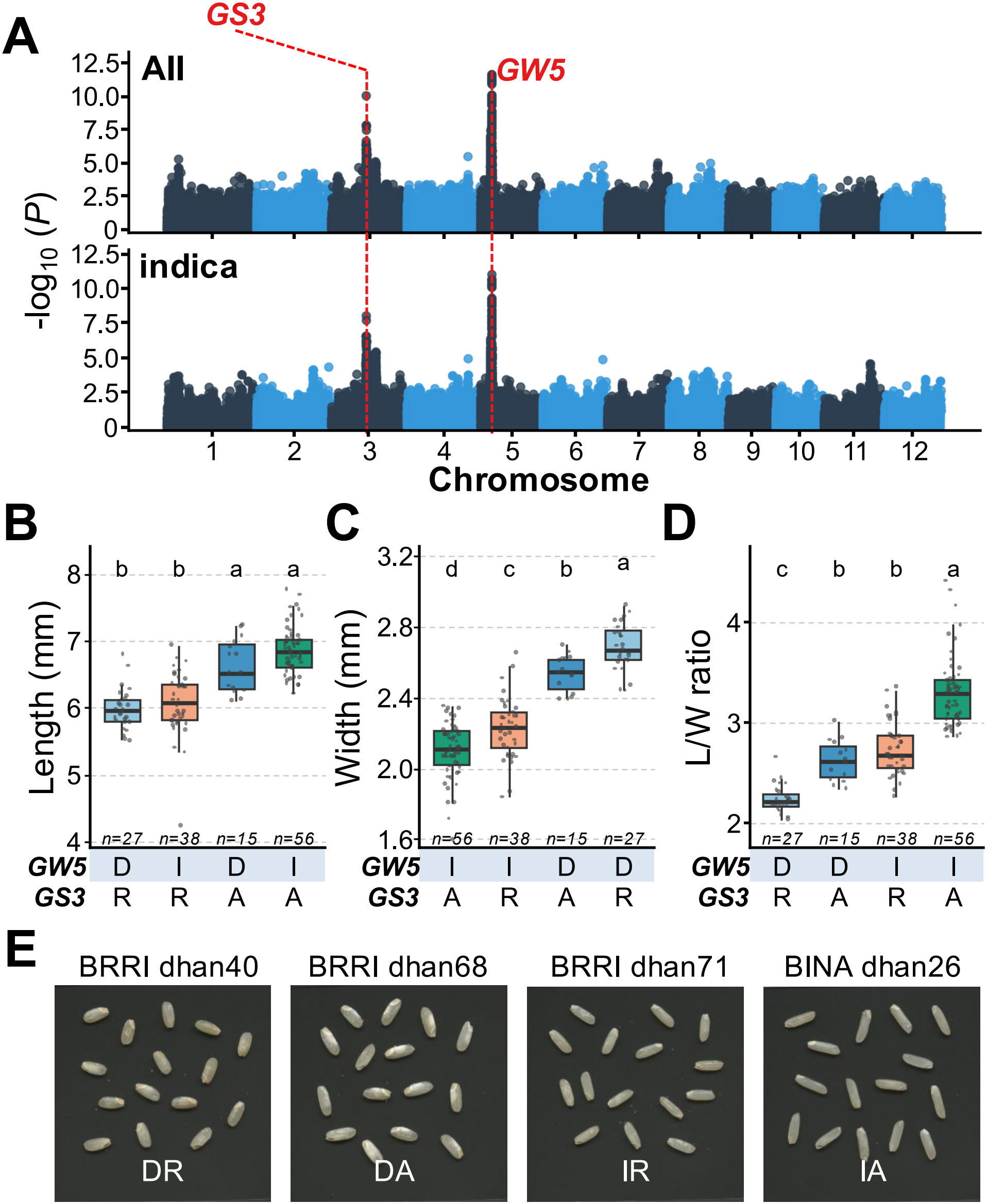
Two-locus combinations of *GW5* and *GS3* partition grain shape into discrete classes. (A) Stacked whole-panel (All, top) and *indica* (bottom) Manhattan plots for the L/W ratio highlighting *GS3* on chromosome 3 and *GW5* on chromosome 5. (B–D) Grain length (B), width (C), and L/W ratio (D) of the four *GW5* × *GS3* classes in *indica* (n = 15–56; Table S6); genotype table below each panel. For *GW5*, “I” and “D” denote the *GSE5* (intact promoter, no deletion) and *GSE5*^DEL1+IN1^ promoter haplotypes (Duan et al. 2017); for *GS3*, “R” and “A” denote the reference and C55* alleles. Different letters denote significant differences among classes (Tukey’s HSD, *P* < 0.05). (E) Representative scans of one cultivar from each class: BRRI dhan40 (DR), BRRI dhan68 (DA), BRRI dhan71 (IR), and BINA dhan26 (IA); the two-letter code lists *GW5* and *GS3* alleles in that order. Alt text: Manhattan plots for grain length-to-width ratio with peaks at *GS3* and *GW5*, box plots of grain length, width, and ratio for four classes defined by *GW5* and *GS3* genotypes, and example grain scans.

Across the four classes, grain length, width, and the L/W ratio fell into a small number of discrete levels (one-way ANOVA followed by Tukey’s HSD; Fig. 6B–D). Grain length was set by *GS3*: classes carrying the C55* (Alt) allele averaged 6.63–6.87 mm and those carrying the Ref allele 5.98–6.07 mm (Fig. 6B). Grain width was set mainly by *GW5*: the *GSE5*^DEL1+IN1^ classes averaged 2.54–2.69 mm and the *GSE5* classes 2.10–2.23 mm, with C55* carriers slightly narrower within each GW5 class (Fig. 6C). Because the two loci act on different dimensions, their combination partitioned the L/W ratio into three levels: 2.23 for the wide, short-grained *GSE5*^DEL1+IN1^/Ref class; 2.63–2.75 for the *GSE5*^DEL1+IN1^/C55* and *GSE5*/Ref classes; and 3.31 for the narrow, long-grained *GSE5*/C55* class (Fig. 6D). Scans of representative varieties from each class showed the corresponding differences in grain appearance (Fig. 6E). The classes also differed in breeding origin. The long-grain C55 allele was carried by 72 of 121 indica BRRI and BINA varieties but by only 1 of 18 local indica cultivars (Fisher’s exact test, P = 1.3 × 10⁻⁵), and the narrow, long-grained GSE5/C55 class comprised 55 modern varieties and a single local cultivar (Tables S4 and S6).

## Discussion

We established a high-depth whole-genome-sequenced diversity panel of 181 Bangladeshi rice cultivars (49.9–215.9× coverage; mean 91.0×) and demonstrated its utility for genetic mapping of grain color, width, and length. Across three major trait axes, the panel recovered causal coding and structural alleles, *Rc* C470fs and *Rc-s* for pericarp color, *GW5* promoter INDELs for width, and *GS3* C55* for length, while illustrating how population structure (at *BH4*) and extended pericentromeric LD (around *GS3*) can generate secondary association peaks.

### High-depth sequencing resolves structural variation at *GW5*

High sequencing depth also allowed the *GW5* promoter structural variants to be typed directly from read depth and breakpoints. Because the Nipponbare reference itself carries DEL2, the 1,209-bp sequence that defines the intact *GSE5* promoter is absent from the reference and cannot be represented by reference-based SNP and INDEL calls; local assembly of reads recovered it in *GSE5* accessions. The rare *GSE5*^DEL1^ and *GSE5*^IN1^ accessions identified in this way separate DEL1 from IN1, and could be used to test in planta whether DEL1 alone reduces *GSE5* expression and widens the grain, as promoter–reporter assays suggest (Duan et al. 2017).

### Population structure reflects the history of rice breeding in Bangladesh

The genome-wide structure of the panel reflects the history of rice breeding in Bangladesh. Joint analysis with the IRRI 3K panel placed the accessions in three subpopulations of *Oryza sativa* (*indica*, *aus*, and *aromatic*), and breeding origin mapped clearly onto this structure. Varieties from BRRI and BINA fell almost entirely within the *indica* clade, whereas the *aus* and *aromatic* groups were composed almost exclusively of local landraces (Fig. 1B). Modern improvement thus appears to have operated on a narrow *indica* base, leaving the *aus* and *aromatic* groups outside the elite gene pool.

This separation indicates where unexploited variation now resides. The broader value of *aus* and *aromatic* germplasm is well documented. *Aus* landraces such as Nagina 22 carry heat and drought tolerance (Poli et al. 2013), and the *aus* variety Kasalath donated the phosphorus-uptake locus *PSTOL1*/*Pup1* (Gamuyao et al. 2012), while *aromatic* varieties supply the fragrance and quality that command premium prices in the local market (Mottaleb et al. 2017). Introgressing *aus* germplasm into the elite *indica* background may therefore be a route to varieties that combine the resilience and functional diversity of the traditional gene pool with the grain quality and yield of modern cultivars. The panel and mapping approach established here provide a starting point for identifying the alleles that such breeding would target, as our detection of the functional *Rc* allele within the *aus* group illustrates.

Because cultivation season did not track genetic structure within the *indica* clade (Fig. 1B), seasonal class is unlikely to have confounded the grain associations reported here; seasonal adaptation in this germplasm may instead depend on a small number of photoperiod and heading-date loci acting on a shared *indica* background.

### Pigmentation alleles and the aus red-rice reservoir

Functional red-pericarp *Rc* alleles were enriched in the *aus* subpopulation (7/7 *aus* accessions) alongside selected traditional *aromatic* (5/33) and *indica* (8/141) lines, including the modern cultivars BRRI dhan84 and BINA dhan20, whereas 159 accessions carried the domesticated 14-bp C470fs deletion and two BRRI *indica* varieties (BRRI dhan80 and BRRI dhan50) carried the rare *Rc-s* C451* allele (Table S4). Because demand for antioxidant-rich pigmented rice is growing (Custodio et al. 2016, 2019), this WGS-resolved catalog of *Rc* haplotypes identifies potential donors in several subpopulation backgrounds.

Yellowness (*b*\*) additionally mapped to the hull-color gene *BH4* (Fig. 3), but this association is unlikely to reflect a causal effect on grain color. We measured dehulled brown rice, whose color is set by the pericarp, a tissue derived from the ovary wall, whereas *BH4* pigment is deposited in the hull, which derives from the lemma and palea. Our data instead point to confounding by population structure. Twelve of the 15 *BH4* Alt carriers also carried functional *Rc*, 14 of the 15 were local cultivars or landraces, and once *Rc* genotype was accounted for, *BH4* had no detectable effect on *b*\*. The *BH4* signal therefore most likely reflects co-retention of ancestral hull and pericarp alleles in traditional *aus*, *aromatic*, and *indica* landraces. This example shows that a locus with no plausible effect on the measured tissue can reach genome-wide significance in a structured panel, so stratified or conditional analyses are needed before such signals are interpreted.

### Pericentromeric linkage disequilibrium around *GS3* accounts for secondary chromosome 3 peaks

Because rice cultivars undergo strong selection and exhibit extensive LD (decaying to *r*² = 0.2 at 471 kb in *indica* and 877 kb panel-wide; Fig. S2), major domestication alleles can generate secondary peaks several megabases away, particularly across low-recombination centromeric intervals. Our initial single-locus *indica* GWAS detected signals at *GL1D* (16.88 Mb) and *GAMYBL2*–*OsMADS87* (21.21–21.43 Mb) in addition to *GS3* (16.73 Mb). However, our 438-variant *GS3* ± 5 kb catalog excluded C-terminal loss-of-function alleles (Mao et al. 2010), and haplotype cross-tabulation (Table S5B), LD mapping across the centromere (*r*² = 0.59–0.72; Fig. 5C), and conditional MLM adjusting for *GS3* C55* (Fig. S7A) detected no independent effect of *GL1D* or *GAMYBL2*–*OsMADS87* on grain length in this panel. Because the minority haplotype classes were small (n = 3–9), modest independent effects cannot be excluded.

This result underscores a general methodological lesson for rice GWAS in structured national panels: long-range haplotype blocks bridging centromeres (here ∼4.7 Mb, from *GS3* at 16.73 Mb to *OsMADS87* at 21.43 Mb) can elevate biologically plausible candidate genes (such as *OsGAMYBL2* and *OsMADS87*; Chen et al. 2016; Gao et al. 2018) above suggestive thresholds solely through hitchhiking with a nearby master QTL like *GS3*. Explicit conditional analysis and stratified cross-tabulation are therefore advisable before prioritizing linked peaks for functional validation or marker-assisted selection.

### Recombining loci for predictable grain-shape design

Taken together, grain shape in Bangladeshi *indica* rice is governed principally by two unlinked loci of large effect: *GS3* for grain length and *GW5* for grain width, whose combinations resolve the L/W ratio into three discrete phenotypic classes (Fig. 6). For breeding programs at BRRI and BINA, selection on causal *GS3* C55* and *GW5* promoter haplotypes directly determines target grain dimensions without needing secondary Chr 3 proxy markers. The long-grain *gs3* C55* allele was nearly confined to modern varieties: among *indica* accessions, it was carried by 72 of 121 BRRI and BINA varieties but by only 1 of 18 local cultivars (Fisher’s exact test, P = 1.3 × 10⁻⁵; Table S6), and the narrow, long-grained *GSE5*/C55* class comprised 55 modern varieties and a single local cultivar. Long, slender grain therefore appears to have entered the Bangladeshi indica pool largely through modern breeding, whereas traditional indica landraces retain short-grain *GS3* alleles. These loci may also carry pleiotropic value; loss-of-function *gs3* alleles can lower methane emissions while increasing grain yield (Kwon et al. 2023), although such traits remain to be evaluated under Bangladeshi field conditions.

In conclusion, this study establishes a deep-coverage WGS diversity panel of 181 Bangladeshi rice cultivars spanning modern BRRI/BINA varieties and traditional *aus*, *aromatic*, and *indica* landraces, together with quantitative brown-rice grain phenotypes. The panel recovered *Rc*, *GW5*, and *GS3*, and showed that secondary signals at *BH4* and at *GL1D* and *GAMYBL2*–*OsMADS87* are best explained by population structure and by LD with *GS3* C55*, respectively. The publicly available sequencing reads, genotype data, and phenotypes provide a foundation for dissecting agronomic, quality, and stress-resilience traits in South Asian rice germplasm.

## Data availability

Raw whole-genome sequencing reads for all 181 Bangladeshi rice accessions are publicly available in the DDBJ Sequence Read Archive (DRA) under BioProject accession PRJDB42629 (BioSample accessions SAMD01935955–SAMD01936135; Experiment accessions DRX1055609–DRX1055789; Run accessions DRR1080024–DRR1080204; Table S1).

Genotype data (PLINK and VCF formats), phenotypes, GWAS summary statistics, and all analysis scripts are available at Zenodo (10.5281/zenodo.24962314; Aguilar-Ariza et al. 2026). Variant coordinates refer to Os-Nipponbare-Reference-IRGSP-1.0. The grain image-analysis pipeline is available at https://github.com/anaguilarar/crop-cv. Supplemental Tables S1–S6 and Supplemental Figures S1–S7 are available with the manuscript.

## Acknowledgments

We thank Maki Saiki, Chiaki Masuda, Kayo Aizawa, and Emiko Yokota for technical support. Gemini (Google) and Claude (Anthropic) were used for language editing, and Claude for writing and running analysis scripts, as described in Materials and methods.

## Supplementary material

Figure S1. Principal component analysis of the Bangladeshi rice panel annotated by breeding source and cultivation season. (A) PCA of genome-wide SNPs for all 181 Bangladeshi accessions (PC1, 39.84%; PC2, 13.57% of the total genetic variance). (B) PCA recomputed within the *indica* subpopulation alone (n = 141; PC1, 22.8%; PC2, 15.9%). In both panels, point color denotes breeding source (BINA, blue; BRRI, red; Other/Local, green) and point shape denotes the recommended cultivation season (circle, Aman; triangle, Aus; square, Aus/Boro; cross, Boro). BRRI and BINA varieties occupy a single dense cluster, whereas the peripheral clusters consist almost entirely of Other/Local accessions; cultivation season is dispersed across the plots rather than forming season-specific groups.

Figure S2. Genome-wide linkage disequilibrium (LD) decay. Mean squared allele-frequency correlation (r²) between SNP pairs is plotted against physical distance for the full panel (All, blue) and the *indica* subpopulation (red). Points are bin means (5 kb bins) and lines are the fitted decay curves. The horizontal dashed line marks r² = 0.2; the vertical dotted lines mark the distance at which mean r² falls to that value (All, 877.4 kb; *indica*, 471.0 kb). LD was computed for SNP pairs within 1 Mb.

Figure S3. **Workflow of the deep-learning image-analysis pipeline.** (A) Dehulled brown rice was scanned on a flatbed scanner. Grains in the training images were annotated manually in Roboflow (Manual labeling), and the annotated set was used to fine-tune a Mask R-CNN instance-segmentation model with a ResNet-50 backbone in PyTorch (Mask R-CNN training). The trained model assigns a separate mask to every grain in a new image (Inference; each mask shown in a distinct color). From each mask the pipeline extracts the morphological descriptors (length, width and perimeter, and the traits derived from them) and the per-pixel CIE *L*\**a*\**b*\* color values of that individual grain (Individual traits extraction). (B) Dehulled brown rice. From left: raw scan; per-seed Mask R-CNN segmentation (each seed as a distinct colored mask); and a segmented seed annotated with the extracted measurements (perimeter, green outline; length, major axis; width, minor axis). Top and bottom rows show red/brown- and white-pericarp grains. (C) CIE *L*\**a*\**b*\* maps for representative red/brown (top) and white (bottom) grains: original grain and pixel-wise maps of *L*\*, *a*\*, and *b*\*.

Figure S4. Grain-color GWAS within the *indica* subpopulation. Genome-wide Manhattan plots for (A) the 50% quantile of the per-grain *a*\* distribution (a_05) and (B) the 50% quantile of the *b*\* distribution (b_05), from the GWAS restricted to the 141 *indica* accessions. Chromosomes 1–12 are shown in alternating shades and the red point marks the most strongly associated variant. Both traits give a single dominant peak on chromosome 7 at *Rc*. The *BH4* lead variant on chromosome 4 is absent because it falls below the MAF threshold within *indica* (4 of 141 accessions).

Figure S5. Grain-width GWAS within the *indica* subpopulation. Genome-wide Manhattan plot for grain width in the 141 *indica* accessions; chromosomes 1–12 are shown in alternating shades and the red point marks the most strongly associated variant. As in the whole panel, a single dominant peak on chromosome 5 resolves to *GW5*.

Figure S6. Grain length by genotype at the two lead variants of the *GL1D* locus adjacent to *GS3*. (A) Grain length by genotype at variant I (position 16,877,583; 3′ region of the gene), the lead variant of the *indica*-subpopulation scan. (B) Grain length by genotype at variant II (position 16,884,373; promoter region), the lead variant of the whole-panel scan; box color denotes subpopulation (*indica*, red; *aromatic*, purple; *aus*, green). Ref, the Nipponbare reference allele; Alt, the alternative allele; n, number of varieties; *P* values are from Welch’s t-test between the Ref and Alt groups. (C) Structure of *GL1D* (filled boxes, exons; line, introns) with the positions of variants I and II indicated by red dashed lines.

Figure S7. **Conditional GWAS and the *GAMYBL2*–*OsMADS87* locus.** (A) Indica grain-length GWAS conditioned on *GS3* C55* (Chr3:16,733,441), showing loss of the chromosome 3 peaks and no locus exceeding the Bonferroni threshold (7.56). (B, C) Grain length by *GAMYBL2*–*OsMADS87* haplotype in *indica* without conditioning (B) and *OsMADS87* gene diagram (C: I, A53V [21,429,113]; II, 18-aa exon INDEL [21,428,768]; III, lead SNP [21,428,513]).

## Supplemental tables (Tables S1–S6)

Table S1: Accession metadata, WGS depth, DDBJ accessions (BioProject PRJDB42629), and brown-rice grain phenotypes for all 181 Bangladeshi rice cultivars.

Table S2: Oryzabase Trait Ontology terms used for candidate-gene screening.

Table S3: Curated candidate grain-shape and seed-color genes.

Table S4: *GW5* promoter haplotypes, *Rc* functional alleles, and *BH4* genotypes across the 181-cultivar panel.

Table S5A: Complete pre-MAF WGS variant catalog across *GS3* ± 5 kb (438 variants; no loss-of-function mutations in exons 3–5).

Table S5B: Full *GS3* × *GAMYBL2*–*OsMADS87* cross-tabulations, nested ANOVA, Chr 3 LD metrics, and conditional GWAS comparisons.

Table S6: *GW5* promoter haplotypes, *GS3* C55* genotypes, *GW5* × *GS3* classes, and grain dimensions of the indica accessions (n = 141).

